# Mapping variant effects on neuronal activity using a novel *in vivo* ORF screening platform

**DOI:** 10.64898/2026.12.10.772973

**Authors:** Tomasz Kula, Michael B. Sherman, Simrat Kaur Dhillon, Justin McMahon, Angelo Novielli, Beth Stevens, Bernardo L. Sabatini

**Affiliations:** Howard Hughes Medical Institute, Department of Neurobiology, Harvard Medical School, Boston, MA 02115, USA; Society of Fellows, Harvard University, Cambridge, MA 02138, USA; Broad Institute of MIT and Harvard, Cambridge, MA 02142, USA; F.M. Kirby Neurobiology Center, Boston Children’s Hospital, Boston, MA 02115, USA; Howard Hughes Medical Institute, Boston Children’s Hospital, Boston, MA 02115, USA; Kempner Institute for the Study of Natural and Artificial Intelligence, Harvard University, Boston MA 02134

## Abstract

Pooled genetic screening is a powerful tool to interrogate the function of many genes or gene variants simultaneously. However, its application in animals has been limited by the challenge of delivering single, permanent perturbations to cells *in vivo*. Here we develop an approach to perform well-controlled *in vivo* open reading frame (ORF) screens that relies on the irreversible integration of a single AAV genome into an engineered landing pad in the mouse Rosa26 locus. Integration activates transcription of the ORF carried by the promoterless AAV. We apply this platform to characterize the effect of 71 epilepsy-associated variants and controls, finding bidirectional, dose-dependent regulators of neuronal activity using both Perturb-Seq and sort-based readouts. To demonstrate the scalability of this platform, we perform *in vivo* saturation mutagenesis of the epilepsy risk gene *GABRB3*, screening the impact of 9,460 mutants on neuronal activity and identifying >100 combined gain-of-function and loss-of-function variants. The landing pad mouse provides a general tool to enable mosaic perturbation and *in vivo* ORF screening in a variety of tissues and biological contexts.

## Introduction

Characterizing the functional implications of protein-coding variants is a key goal of human genetic research. Large-scale exome sequencing studies have identified thousands of variants found disproportionately in patients with multiple neuropsychiatric diseases, including bipolar disorder^1^, schizophrenia^2^, epilepsy^3^, and autism^4^. Understanding the functional impact of these variants is critical to determine which are causal, identify shared mechanisms of disease pathology, and inform patient care. This is especially the case for developmental epileptic encephalopathies (DEEs), a group of severe, early-onset epilepsies characterized by developmental impairment^5,6^. DEEs often arise due to dominant *de novo* mutations and broad genetic analysis, such as exome sequencing, identifies a genetic cause in approximately one third of cases^7,8^. Through academic research and the implementation of sequencing in clinical care, at least 115 distinct genes and several thousand variants have been implicated in DEE^9,10^, but a vast majority remain uncharacterized.

Much has been learned from the characterization of select DEE variants. Electrophysiological analysis in heterologous systems has been used to study 10s of variants from various gene families^11–14^. One emerging theme from this work is that disparate mechanisms can give rise to DEE, even within mutants of the same gene. For example, variants in subunits of the ionotropic GABA_A_ receptor have been found to cause DEE through both loss-of-function (LoF) and gain-of-function (GoF) mechanisms^15–19^. LoF variants are expected to reduce inhibitory synaptic transmission and lead to increased excitability. In contrast, the mechanism by which GoF variants cause DEE remains unresolved; proposed explanations include preferential silencing of inhibitory neurons or enhancing depolarizing GABA signaling in the developing brain.

Importantly, DEE caused by GoF and LoF variants differs in clinical presentation, with GoF variants typically causing more severe disease with earlier seizure onset, more profound developmental delay, and higher rates of pharmacoresistance^16–19^. Such differences highlight the clinical value of variant characterization. DEE variants have also been studied in a variety of animal models, including genetically-modified mouse lines^20–22^. These tools are critical to understand the function of variants in the complex environment of an intact brain, but they are slow and costly to generate and have therefore only been applied to a limited number of DEE variants^23,24^. This underscores the need for scalable tools for *in vivo* characterization of variant function.

Pooled open reading frame (ORF) screens enable the study of many gene variants simultaneously. *In vitro* ORF screens are typically performed using lentiviral delivery of perturbations, which enables permanent ORF expression and control of perturbation multiplicity of infection (MOI)^25,26^. However, because of its limited spread, potential toxicity, and difficult to control MOI, lentivirus is less utile *in vivo*. Adeno-associated virus (AAV) is the preferred tool for gene delivery to many tissues in mice, but MOI can be difficult to control and the episomal nature of AAV genomes can limit expression strength and leads to genome dilution, especially during cell division. Due to these delivery limitations, few ORF screens have been conducted *in vivo*^27,28^ and, to our knowledge, no pooled ORF screens have been performed in mouse neurons.

Here we develop a system for performing well-controlled pooled and Perturb-seq ORF screens in mice. Our approach leverages Cre-mediated integration and subsequent expression of a single AAV into an engineered landing pad in the Rosa26 locus. We apply this approach to measure the effect of 59 DEE-associated variants on neuronal function, using a Fos-based activity readout across gene dosage levels as well as unbiased single nucleus RNA-seq (snRNA-seq). Finally, we take advantage of the scalability of our screening system to perform *in vivo* saturation mutagenesis of the GABRB3 protein, characterizing the impact of 9,460 variants on neuronal excitability and providing a comprehensive structure-function map of a DEE risk gene.

## Results

### Design and characterization of the CAG landing pad mouse

We designed a system for well-controlled ORF screening using AAV gene delivery. Our approach relies on genetically-modified mice with a “landing pad” sequence knocked into the Rosa26 safe-harbor locus (**Figure 1a**). The landing pad encodes a CAG promoter and lox sites for Cre-mediated integration. Landing pad mice can be infected with AAV donors that encode genes of interest but do not express them due to the lack of a promoter. Cre-mediated recombination integrates the payload from one AAV into the landing pad, resulting in the permanent expression of a single genetic perturbation per cell. Because the design ensures that only a single integration event occurs, AAV can be used at the high titers that normally result in multiple infectivity.

**Figure 1.**
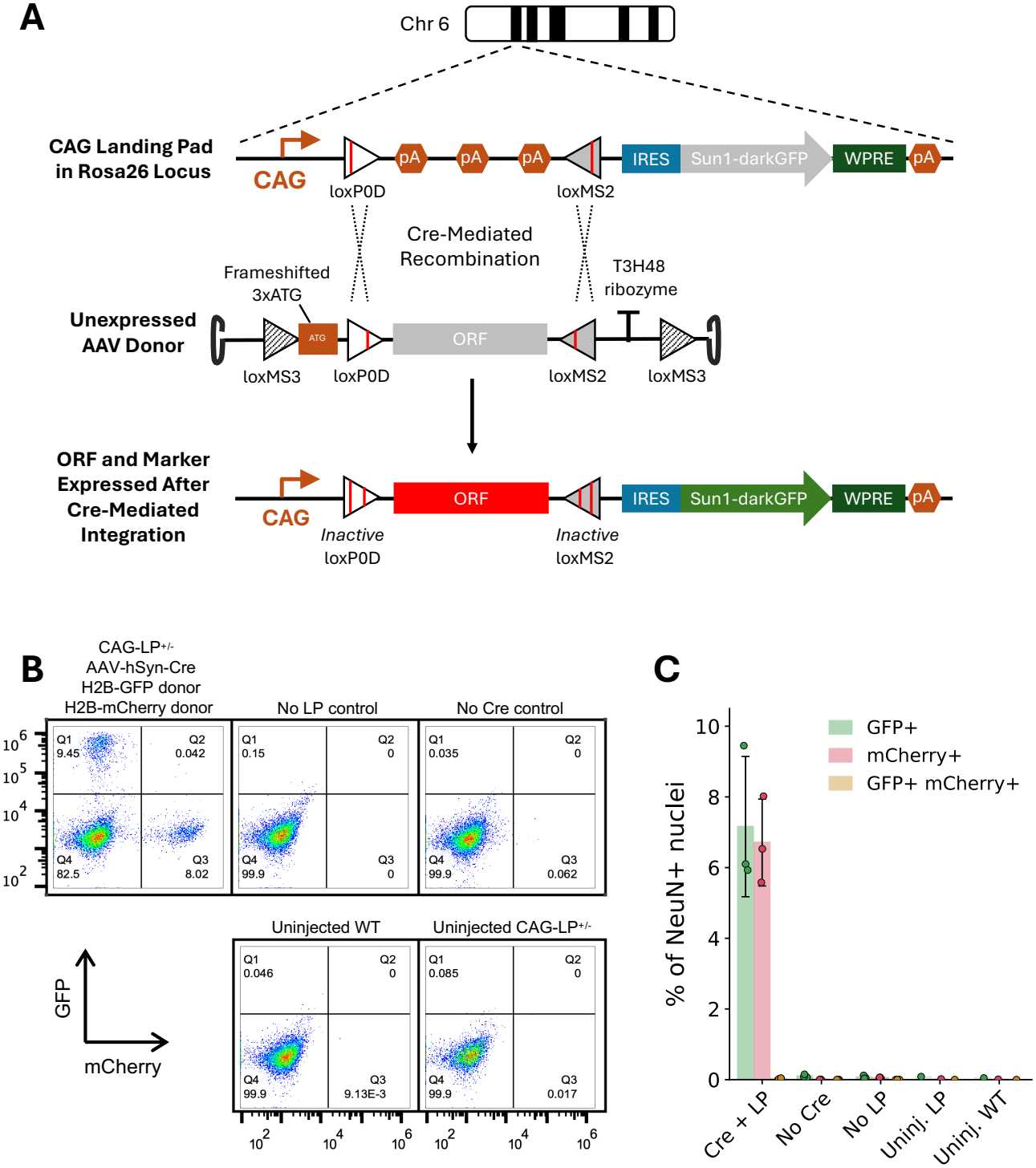
Overview of CAG-LP screening approach. (a) Schematic of CAG-LP and donor AAV. The CAG-LP mouse line has a modified Rosa26 locus with a CAG promoter, set of half-mutant (loxLE) lox recombinase sites flanking a transcriptional stop cassette, and a downstream IRES-Sun1-darkGFP-6xMyc selectable marker. The donor AAV encodes an ORF flanked by complementary half-mutant lox sites. There is no promoter on the AAV, preventing ORF expression. The T3H48 ribozyme destabilizes residual AAV-derived transcripts while frameshifted translation initiation sequences (3x ATG) prevent in-frame ORF translation from residual AAV-derived transcripts. Cre-mediated recombination integrates one AAV payload into the CAG-LP, leading to expression of the encoded ORF and expression of the Sun1-darkGFP-6xMyc selectable marker. Following integration, the lox sites in the CAG-LP become double-mutant to prevent subsequent integration events. (b) Flow cytometry of nuclei purified from a CAG-LP^+/-^ mouse 6w post-injection with LP-AAV-donor-H2B-mCherry (5e11vg), LP-AAV-donor-H2B-GFP (5e11vg), and AAV-hSyn-Cre (3e11vg) (top left panel). The remaining panels show controls: the same viruses injected into a WT mouse (“No LP control”); CAG-LP^+/-^ mouse injected with only LP-AAV-donor-H2B-mCherry and LP-AAV-donor-H2B-GFP (“No Cre control”); Uninjected CAG-LP^+/-^ mouse; Uninjected WT mouse. Events shown were gated on single nuclei (DAPI) and neuronal nuclei (NeuN+). The LP-AAV-donor contained the loxAR2 half-mutant sites. (c) Quantification of NeuN+ nuclei fractions in GFP+, mCherry+ and GFP-mCherry double-positive gates. Bars show mean and standard deviation for Cre+LP, No Cre, and No LP conditions (n=3 mice each).

Our landing pad involved several key design decisions. First, we used Cre recombinase to mediate integration. This allows the landing pad mice to be combined with Cre driver mouse lines and Cre-expressing viruses to provide cell-type specificity to the genetic perturbation. Second, we selected the lox spacer variants loxP0D^29^ and loxMS2 (see Methods) to mediate integration. These sites were nominated from a screen for highly efficient lox variants that are orthogonal to the commonly used loxP and lox2272 variants (manuscript in preparation) and prevent unwanted recombination between the landing pad and other Cre-dependent lines and viruses. Third, we used half-mutant versions of the lox sites in the landing pad and on the donor AAVs^30^; upon recombination, the lox sites in the landing pad become double-mutant and prevent subsequent integration events. Finally, we included a selectable marker in the genome that is turned on upon successful integration due to the removal of a 3xPolyA stop cassette. We used the nuclear envelope localization of Sun1^31^ fused to the ShadowG^32^ variant of darkGFP and a 6xMyc-tag. This enables the detection and isolation of cells or nuclei with integration events by antibody staining while avoiding any constitutive fluorescent signals that could interfere with reporters or readouts. Knock-in mice containing the landing pad (“CAG-LP” mice) were generated and verified by whole-genome sequencing.

To characterize the performance of the landing pad system, we performed a test with fluorescent proteins. Since preventing payload expression from unintegrated AAVs is critical to our approach, we designed an AAV LP donor vector with no promoter and two additional silencing features: 1) a T3H48 self-cleaving ribozyme to destabilize AAV-derived mRNA^33^, and 2) strong out-of-frame translation initiation sites upstream of the ORFs to prevent functional translation of AAV-derived mRNA. We used retro-orbital (RO) injections to deliver PHP.eB AAV LP donor AAV encoding H2B-mCherry (5e11vg) and H2B-GFP (5e11vg) into *CAG-LP^+/-^* mice, along with PHP.eB AAV-hSyn-Cre (3e11vg) to provide pan-neuronal Cre. We harvested the mouse brains six weeks later and performed flow cytometry on purified cortical nuclei (**Figure 1b-1c**). We observed mosaic nuclear fluorescence of H2B-mCherry and H2B-GFP in a subset of nuclei throughout the mouse cortex (average 7.2% of neuronal nuclei GFP+ and 6.7% mCherry+, n=3 mice). Importantly, we did not observe mCherry or GFP expression above background when the same viruses were injected into WT mice lacking the landing pad (“No LP control”) or into CAG-LP mice in the absence of Cre (“No Cre control”). These controls indicate that expression is integration-dependent and validate robust silencing of unintegrated AAVs (average 161-fold increase in mCherry and 228-fold increase in GFP fluorescence upon integration). Finally, we observed minimal GFP and mCherry double-positive cells (0.03% with loxAR2 half-mutant sites and 0.25% with lox66 half-mutant sites) consistent with the desired single copy expression (**Figure 1c** and **Figure S1**). Taken together, these results demonstrate that the CAG-LP system can be used to efficiently generate well-controlled mosaic ORF perturbations in the mouse brain.

### In vivo neuronal activity screen of epilepsy-associated variants

Having validated the performance of the landing pad system, we applied it to characterize variants associated with DEE through an *in vivo* neuronal activity screen. As a readout, we chose expression of Fos, the protein product of an immediate-early gene that is upregulated in response to neuronal activity^34^. ORFs that increase or decrease neuronal excitability should result in a larger or smaller fraction of cells expressing high levels of Fos respectively. As an initial variant library, we selected eight GABA_A_ receptor subunits and five potassium channels that have been implicated in either early-onset epilepsy or DEE. For each protein, we included the WT gene (n=13) and, where available, a mix of *in vitro* characterized LoF (n=13), GoF (n=23), and uncharacterized (n=10) variants, for a total of 59 variants. We added 12 technical controls and 71 unexpressed negative controls (see Methods) for a total of 142 genes. We paired each gene with two unique barcodes to serve as internal replicates for a total library size of 284. The library was cloned into the LP donor AAV vector, packaged into PHP.eB AAV as a pool, and delivered by RO injection alongside AAV-hSyn-Cre into 3 *CAG-LP^+/-^* animals. Six weeks post-injection, we harvested the mouse cortices, purified nuclei, and stained with anti-GFP antibody to label nuclei with landing pad integration events and anti-Fos antibody to detect levels of Fos^35^. We sorted Sun1-darkGFP+ cortical neuronal nuclei into high (top 25%) and low (bottom 25%) Fos expression pools **(Figure 2a**). We extracted gDNA from sorted nuclei and used PCR and Illumina sequencing to amplify and quantify the barcodes from the integrated ORFs in each cell population.

**Figure 2.**
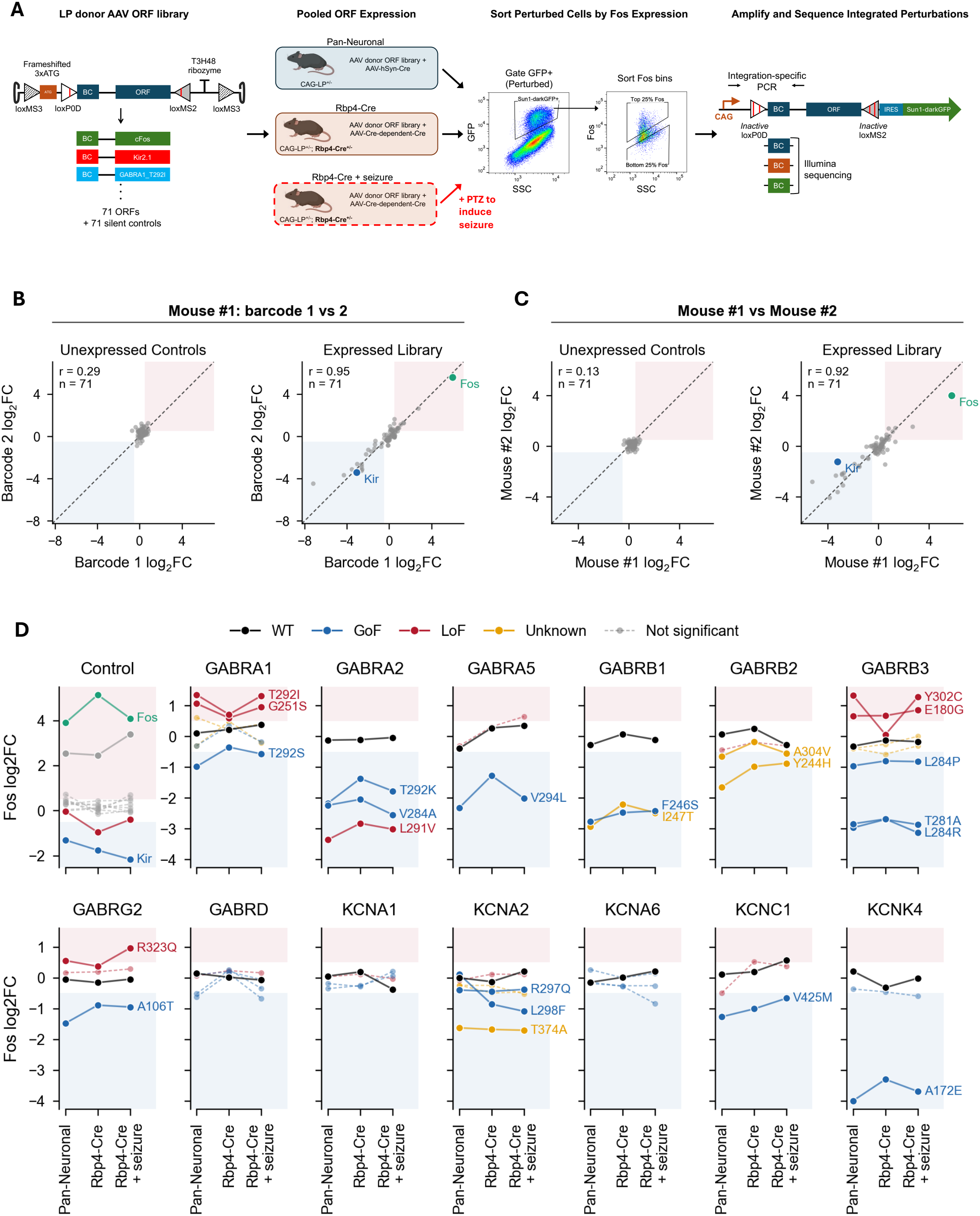
***In vivo* Fos-based screens reveal ORF effects on neuronal activity** (a) Schematic of screens. A library of 71 ORFs was cloned into the LP-AAV-donor with lox71 half-mutant sites. The same ORFs silenced with uORF silent (see Figure 3) were included as silent controls. The LP-AAV-donor-ORF-library (1e12vg) was introduced into CAG-LP^+/-^ mice with AAV-hSyn-Cre (3e11) to mediate pan-neuronal integration (“Pan-Neuronal”) or into CAG-LP^+/-^;Rbp4-Cre^+/-^ mice with AAV-Cre-dep-Cre (3e11vg) to mediate integration into L5 pyramidal cells (“Rbp4-Cre” and “Rbp4-Cre+seizure”). Six weeks post-injection, cortical nuclei were purified, stained, and sorted by FACS. Nuclei were gated for Sun1-GFP+ (containing integration) and the top and bottom 25% of nuclei by Fos staining were sorted. The barcodes of integrated ORFs in each bin were amplified by integration-specific PCR and quantified by Illumina sequencing. The Rbp4-Cre + seizure arm mice received an intraperitoneal (i.p.) injection of pentylenetetrazole (45mg/kg) 90 minutes before harvest. N=3 mice per screen arm. (b) Log2 fold-change (log2FC) of barcode abundance in the Fos-high versus Fos-low bins in a representative mouse from the Pan-Neuronal screen. The log2FC of the two internal barcode replicates corresponding to each silent (uORF silent) or expressed ORF are plotted. (c) log2FC of ORF abundance in the Fos-high versus Fos-low bins compared across two representative mice from the Pan-Neuronal screen. Silent controls (uORF silent) and expressed library are plotted separately. The two internal barcode replicates for each ORF were summed prior to calculating the log2FC. (d) log2FC of ORF abundance in the Fos-high versus Fos-low bins for all ORFs in the library across the three screen conditions. Variants are color-coded based on type: WT (solid black lines), previously characterized GoF (blue), previously characterized LoF (red), or unknown (yellow). Variants that significantly affect Fos abundance (FDR < 0.05 across all screens combined) have solid colored lines. Log2FC and significance were calculated using MAgECK.

We quantified the effect of each ORF on neuronal activity by calculating the ratio of ORF abundance in Fos-high versus Fos-low bins. We observed bidirectional ORF-mediated changes in Fos staining due to expressed genes but not unexpressed controls (**Figure 2b-2c**). These effects were highly reproducible across internal barcode replicates (r=0.95) and across mice (r=0.92). We included the Fos ORF in our library as a technical control and found that it was enriched an average of 15-fold in the Fos-high compared to Fos-low bin (log2FC=3.89, **Figure 2b**). Our library also included a constitutive mutant of the inwardly rectifying Kir2.1 potassium channel, which has been used to reduce neuronal excitability^36^. Expression of Kir2.1, but not an inactive mutant form (mutKir2.1), reduced Fos staining (average log2FC=-1.31 for Kir2.1 vs. log2FC=0.72 for mutKir2.1). We did not observe increased Fos staining due to expression of the NaChBac channel (log2FC=-0.03), which has been previously reported to increase neuronal activity^36^ (see Discussion).

Having observed reproducible effects from control constructs, we examined the effects of the 59 variants in our library (Figure 2d). None of the 13 WT proteins had a significant effect on neuronal activity. By contrast, 23/46 mutants altered Fos levels, with 5 variants increasing (LoF) and 18 variants decreasing (GoF) activity. Notably, since we are overexpressing variants in otherwise WT cells, only LoF variants that are dominant-negative would be expected to increase excitability. Of the 23 scoring variants, the 19 that had previously been studied showed near-complete concordance with past *in vitro* characterization^19,37–56^ (label agreement for 5/5 LoF and 13/14 GoF variants). The only exception was GABRA2 L291V, which had been reported to be LoF^53^ but which consistently exhibited strong GoF effects throughout our screens.

Whereas many GoF variants showed strong effect sizes (8 variants with log2FC < −2), we observed a more limited dynamic range among LoF variants (0 variants with log2FC > 2). To determine whether this reflects underlying biology or specific experimental constraints, we performed two modified versions of the screen. First, to address the possibility that neuronal heterogeneity limits our dynamic range, we repeated the screen in a genetically-defined subset of cortical neurons using Rbp4-Cre mice which preferentially express Cre in layer 5 (L5) glutamatergic neurons (**Figure 2d**, “Rbp4-Cre”). We leveraged the Cre dependence of the landing pad approach to express our library selectively in L5 pyramidal cells by injecting *Rbp4-Cre^+/-^; CAG-LP^+/-^* animals (n=3), by coinjecting the AAV library and an AAV encoding Cre-dependent Cre to boost Cre recombinase expression and integration efficiency (see Methods). Second, we reasoned that increasing circuit activity might sensitize cells to better reveal variants that result in hyperexcitability. To this end, we induced seizures in *Rbp4-Cre^+/-^; CAG-LP^+/-^* library-expressing mice (n=3) using pentylenetetrazole injection 90 minutes prior to harvest (**Figure 2d**, “Rbp4-Cre + seizure”). The “Rbp4-Cre” and “Rbp4-Cre + seizure” screen arms generated highly reproducible data and matched the Pan-Neuronal screen closely (**Figure 2d**), demonstrating the robustness of variant effects across screen conditions. However, the LoF dynamic range remained compressed compared to GoF effects in all three screens, suggesting other limits to the Fos change induced by LoF variants. Taken together, these results validate the landing pad mice as a tool for pooled ORF screening and establish *in vivo* Fos-based screening for characterizing DEE variant function.

### Examining variant dosage effects in vivo using translational regulation

A key challenge with characterizing variant function is achieving appropriate levels of variant expression; insufficient expression can fail to reveal cellular impacts while excessive expression can mask variant differences or introduce artifacts. We designed the CAG-LP with the strong CAG promoter in the transcriptionally-permissive Rosa26 locus for maximal expression. To examine variant dosage effects, we implemented an allelic series of 5’ UTRs to tune ORF translation over a 20-fold range. Our approach built upon previous work^57–59^ and introduced a series of upstream ORFs (uORFs) in the 5’ UTR of the AAV LP donors (**Figure 3a**). Each uORF is frameshifted relative to the downstream gene and is designed to initiate translation inefficiently (∼50%), with leaky ribosomal scanning enabling payload ORF expression if uORFs are bypassed. By placing multiple uORFs in series, we reasoned that we could tune down translation of the payload ORF in roughly two-fold steps.

**Figure 3.**
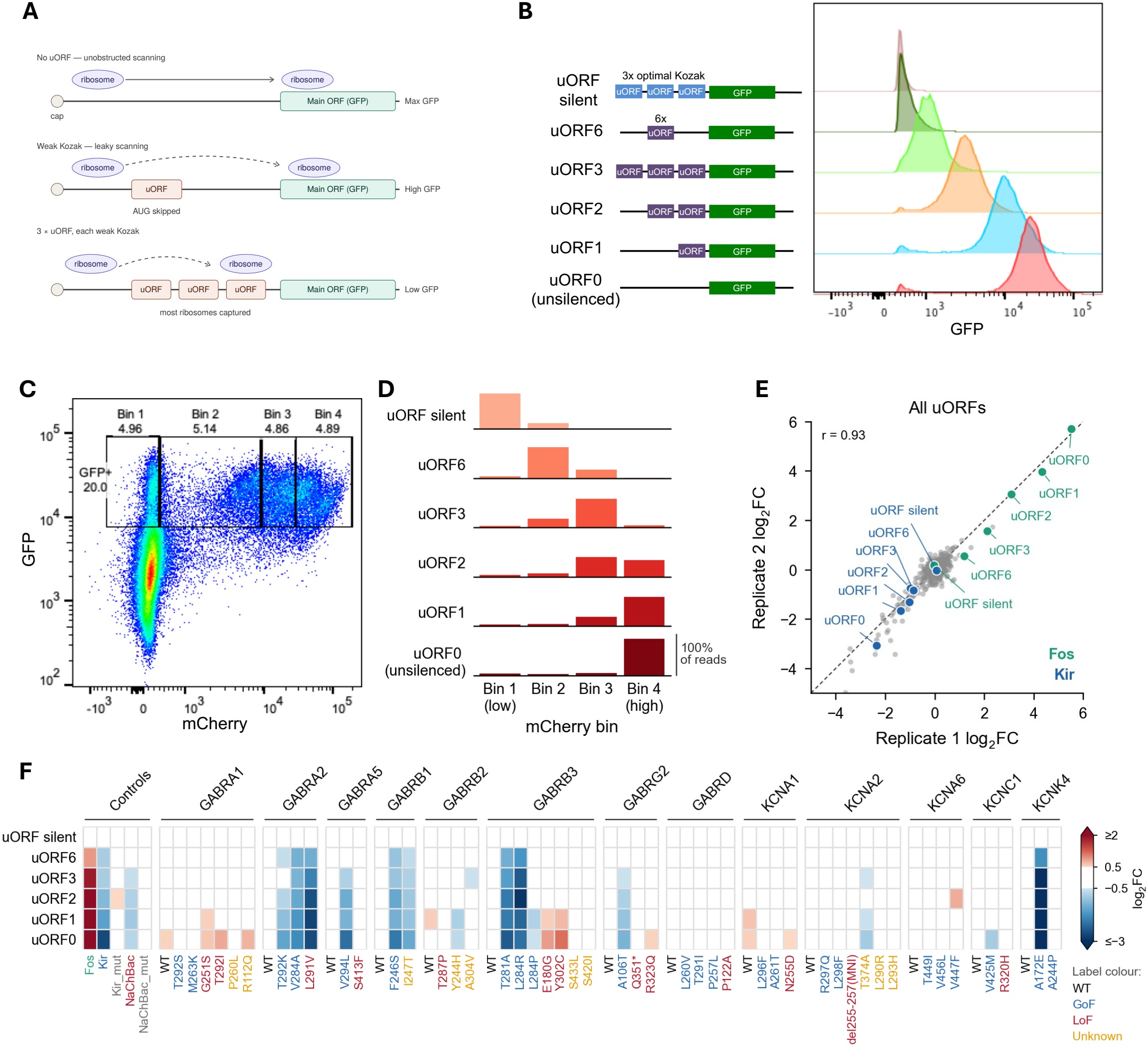
Translational regulation reveals the dosage dependence of activity modulation by DEE variants. (a) Schematic of leaky ribosomal scanning mediating translational regulation of downstream ORFs. Schematic was generated with the help of Claude. (b) Flow cytometry of HEK293T cells expressing GFP regulated by the uORF allelic series. Cells were transduced with low-titer lentiviruses and gated on cells showing above-background fluorescence. uORF silent distribution overlapped with the background (untransduced cells). (c) Gating strategy for CAG-LP test of uORF regulation of H2B-mCherry. Single nuclei (DAPI) were gated for Sun1-GFP+ (integrated payload) and then binned based on mCherry expression for sorting. Representative of n=2 mice. (d) Detection of uORF H2B-mCherry alleles across sorted bins. The bars show the fraction of reads for each uORF allele found in each bin. Data summed across two mice. (e) Reproducibility of the Fos screen log2FC for each variant and uORF expression level. The two internal barcode replicates for each ORF were combined and data are plotted across two pools of mice (n=8 total). (e) Fos screen log2FC for each variant and uORF expression data. Data were pooled across barcode replicates and n=8 total mice. Variant labels are color-coded based on *in vitro* characterization in previous studies.

To establish the translational allelic series, we cloned 5’ UTRs containing 1, 2, 3, or 6 uORFs upstream of a reporter GFP (**Figure 3b**). We used a 5’ UTR with no uORFs (uORF0) as an unsilenced control, and a construct with 3 optimal Kozak sequence uORFs (reported translation initiation efficiency >95% each^57^) as a fully silenced control (“uORF silent”). We delivered the constructs into HEK293T cells by low-MOI lentiviral transduction and measured GFP levels in transduced cells by flow cytometry. We observed expression tuning with 2- to 3-fold reductions in GFP expression with uORFs 1, 2, and 3, and an additional expression reduction with uORF6.

To validate this approach in the context of our landing pad pooled screens, we cloned AAV LP donors with the allelic series upstream of H2B-mCherry. We introduced this H2B-mCherry pool along with AAV-hSyn-Cre into *CAG-LP^+/-^* mice (n=2). After six weeks, we purified nuclei from each mouse cortex, stained with anti-GFP to label nuclei with integrated payloads, and sorted nuclei into four bins based on H2B-mCherry expression (**Figure 3c**). Sequencing of the uORF alleles represented in each H2B-mCherry bin confirmed that the allelic series monotonically tunes expression in our landing pad system and that expression levels can be detected by combined barcode and uORF cassette sequencing (**Figure 3d**).

Having verified the technical performance of the translational tuning system, we applied it to characterize the dosage response of the variants in our library. We cloned the library of 59 variants and 12 controls into vectors with each of the six uORF alleles (71 variants x 6 expression levels x 2 barcodes for 852 total constructs) and repeated the Pan-Neuronal Fos screen as before (n=8 mice across two replicates). We observed strong concordance of results across replicates (r=0.93) and clear dose response of the Fos and Kir2.1 controls (**Figure 3e**). Notably, all constructs with the uORF silent allele showed no impact on Fos staining, including the Fos technical control (log2FC=0.07), verifying complete silencing of payloads with this control (**Figure 3e-3f**). We observed dose-dependent activity tuning across all functional variants. No LoF variants showed significant effects with expression attenuated more than 2-fold. By contrast, eight GoF variants and the Kir2.1 control retained activity (log2FC < −0.5) at the lowest tested expression level (3-5% of full expression). At this expression level, 6 variants showed stronger modulation of activity than Kir2.1 (log2FC=-0.85), with the KCNK4 A172E (log2FC=-1.80) and GABRB3 L284R (log2FC=-1.72) variants showing especially potent effects. Together, these data validate translational regulation for expression tuning in the landing pad system and reveal the dosage dependence of activity modulation by DEE variants.

### Transcriptional profiling of DEE variant effects with in vivo Perturb-Seq

To gain a deeper understanding of the cellular consequences of DEE variant expression, we performed snRNA-seq of perturbed cells (Perturb-Seq^60^). To maximize transcriptional effects and limit cell-type heterogeneity, we selected the highest expression level (uORF0) of the 71 ORF library in the Rbp4-Cre + seizure condition described above (**Figure 4a**). We sorted Sun1-darkGFP+ ORF-expressing nuclei from two mice and processed them using a modified version of 10X Flex V1 snRNA-seq, with custom probes to detect the ORF barcode integrated into the landing pad and expressed in each nucleus. We recovered 60,986 nuclei profiles and assigned ORF perturbations in 36,342 nuclei (59.6%). Consistent with the Rbp4-Cre driver line targeting L5 IT/ET pyramidal cells, we found that 95% of ORF-assigned nuclei were excitatory neurons and 71% spanned L4/5, L5, and L5/6 IT/ET cell types (**Figure 4b**). We focused our downstream analysis on these nuclei.

**Figure 4.**
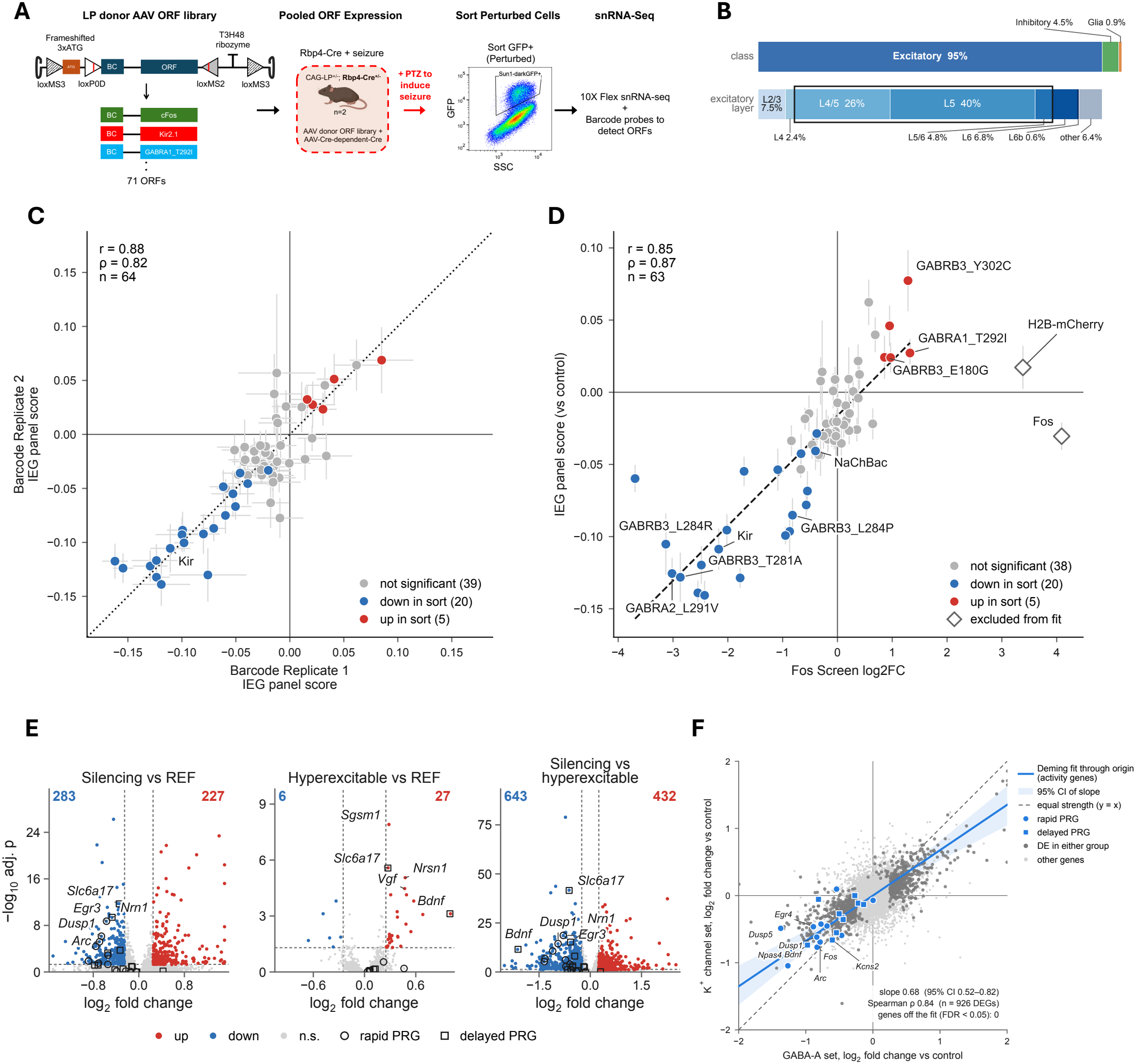
***In vivo* Perturb-Seq confirms bidirectional variant effects on neuronal activity and reveals a shared transcriptional response across GABA-A and potassium channel variants.** (a) Schematic of approach. The 71 ORF library (fully expressed) was introduced into CAG-LP^+/-^; Rbp4-Cre^+/-^ mice (n=2). Six weeks post-injection, seizures were induced in the mice with i.p. pentylenetetrazole (PTZ, 45mg/kg) 90 minutes before harvest. Nuclei were purified, stained, and sorted for Sun1-GFP+ indicating integration events. Sorted nuclei were processed for snRNA-seq using a modified version of 10X Flex V1 with additional capture of ORF barcodes. (b) Cell types of recovered nuclei with assigned ORFs. Cells were labeled with MapMyCells and filtered for MapMyCells probability >0.7. (c) IEG panel scores for each variant, calculated separately for the two internal barcode replicates. The IEG panel score is the mean log-normalized expression of 12 rapid primary response genes (Tyssowski et al., 2018), averaged across cells carrying the variant. Each cell’s score is shown relative to control-construct cells. Variants with at least 10 cells in each replicate are shown (n=64). The dotted line shows y=x. (d) IEG panel score plotted against the matched Rbp4-Cre + seizure Fos sort screen log2FC. The IEG panel score was combined across barcode replicates and is shown relative to control-construct cells. The dashed line shows the fit. The Fos and H2B-mCherry constructs (open diamonds) are technical controls for the sort and were left out of the fit and the correlations (n=63 variants used in fit). (e) Pseudobulk differential expression in L5 neurons for silencing variants versus control constructs (left panel), hyperexcitable variants versus control constructs (middle panel), and silencing versus hyperexcitable variants (right panel). The variants were selected based on the FDR < 0.05 in the combined Fos sort-based screens (n=20 silencing and n=5 hyperexcitable variants). Circles and squares outline rapid and delayed primary response genes (PRGs; Tyssowski et al., 2018). (f) Log2FC versus control constructs for each gene, comparing silencing GABA-A receptor variants (x-axis; n=8: GABRA2 T292K, GABRA2 V284A, GABRA5 V294L, GABRB1 F246S, GABRB1 I247T, GABRB3 T281A, GABRB3 L284R, GABRG2 A106T) with potassium channel variants (y-axis; n=3: Kir2.1, KCNA2 T374A, KCNK4 A172E). Each set was compared with a separate half of the control constructs (3 out of 6), so the two axes do not share a baseline. Fold changes were estimated by pseudobulk PyDESeq2. The solid line is a Deming regression through the origin fitted to primary response genes. To find genes that depart from the shared response, each gene’s residual from the fitted line was tested against its combined standard error (Benjamini–Hochberg correction). No gene deviated significantly (FDR < 0.05).

We examined whether the transcriptomic data recapitulate the Fos sort-based screen results. We generated an immediate early gene signature from the 12 rapid activity genes identified by Tyssowski et al.^61^ and calculated a control-normalized IEG score for each variant barcode in our library (**Figure 4c**). We observed high reproducibility of IEG scores for the two independent barcodes of each variant (r=0.88), confirming the robustness of our perturbation calls. Moreover, the IEG scores mapped onto the bidirectional effects observed in the Fos sort-based screen (**Figure 4d**, r=0.85). Two technical controls that enriched in the sort-based screen, Fos and H2B-mCherry (which was detected as Fos-high due to fluorescent overlap with the Fos staining channel), did not have correspondingly elevated IEG scores. Notably, GABRA2 L291V, which scored as a GoF variant in our sort-based screens but had previously been characterized as LoF, presented a strong GoF transcriptomic signature.

We examined the transcriptional changes resulting from DEE variant expression in more detail. GoF variants produced a broad transcriptional response when compared to nuclei with control constructs (227 genes up, 283 genes down), including strong downregulation of activity-regulated genes (**Figure 4e**, left panel). LoF variants shifted many of the same genes in the opposite direction, with fewer genes reaching significance (27 genes up, 6 genes down), consistent with weaker variant effects (**Figure 4e**, middle panel). Directly comparing cells with GoF and LoF variants identified 1,075 differentially-expressed genes (643 down, 432 up), suggesting that the two classes of variants move cells along a shared axis of transcriptional activity (**Figure 4e**, right panel). In addition to classic activity regulated genes, we observed changes consistent with homeostatic regulation, including the downregulation of potassium channels (9 significantly down-regulated across GoF variants) and more modest down-regulation of GABA_A_ receptor subunits (only *GABRA4* and *GABRG3* reaching significance) (**Figure S2**). To determine whether the transcriptional changes and potential compensatory mechanisms vary by DEE gene class, we compared the transcriptional signature in the strongest GoF GABA-A variants (n=8) and GoF potassium channel variants (n=3). We observed strong transcriptional overlap (Spearman ρ=0.84 across genes differentially expressed in either set, calculated against non-overlapping reference cells) with no genes deviating significantly (FDR < 0.05) from the scaled shared response (**Figure 4f**). This convergence suggests that transcriptional changes, including potential compensatory responses, are not specific to affected channel class but rather reflect a shared downstream signal, likely neuronal activity.

### In vivo saturation mutagenesis of GABRB3

The promise of pooled ORF screening is to characterize large sets of variants simultaneously. Based on the performance and reproducibility of our initial DEE variant screen, we estimated that we could characterize 500 variants per mouse when using pan-neuronal perturbations in the cortex. Taking advantage of this scalability, we generated a saturation mutagenesis variant atlas of DEE gene *GABRB3*. We selected *GABRB3* due to its clinical relevance as one of the most prevalent causes of DEE^62^ and due to the strong phenotypes we observed from GABRB3 GoF and LoF variants in our initial screen (**Figure 2d**).

We designed a library in which every residue of human GABRB3 protien (473aa) is mutated to every other amino acid or a stop codon (**Figure 5a**). We included 473 versions of the WT *GABRB3* gene as controls and 147 select double-mutants. Each ORF was paired with two distinct barcodes to serve as internal replicates for a total library size of 20,160 mutant-barcode pairs. We designed a two-step cloning scheme to enable efficient and cost-effective generation of barcoded saturation mutagenesis libraries using oligo synthesis (see Methods) and verified >80% construct fidelity after cloning. The library was cloned into the LP AAV donor, packaged as a pool, and introduced alongside AAV-hSyn-Cre and a control spike-in of the initial 71 ORF library into 24 *CAG-LP^+/-^* mice. As before, nuclei were purified from mouse cortices 6 weeks post-injection, stained with anti-GFP and anti-Fos, and the of Sun1-darkGFP+ nuclei were sorted based on Fos levels into two pools (top vs bottom 25%). We purified approximately 1 million perturbed (Sun1-darkGFP+) nuclei per mouse cortex and, accounting for sorting loss, achieved a sorted screen representation of approximately 400x per barcode or 800x per variant.

**Figure 5.**
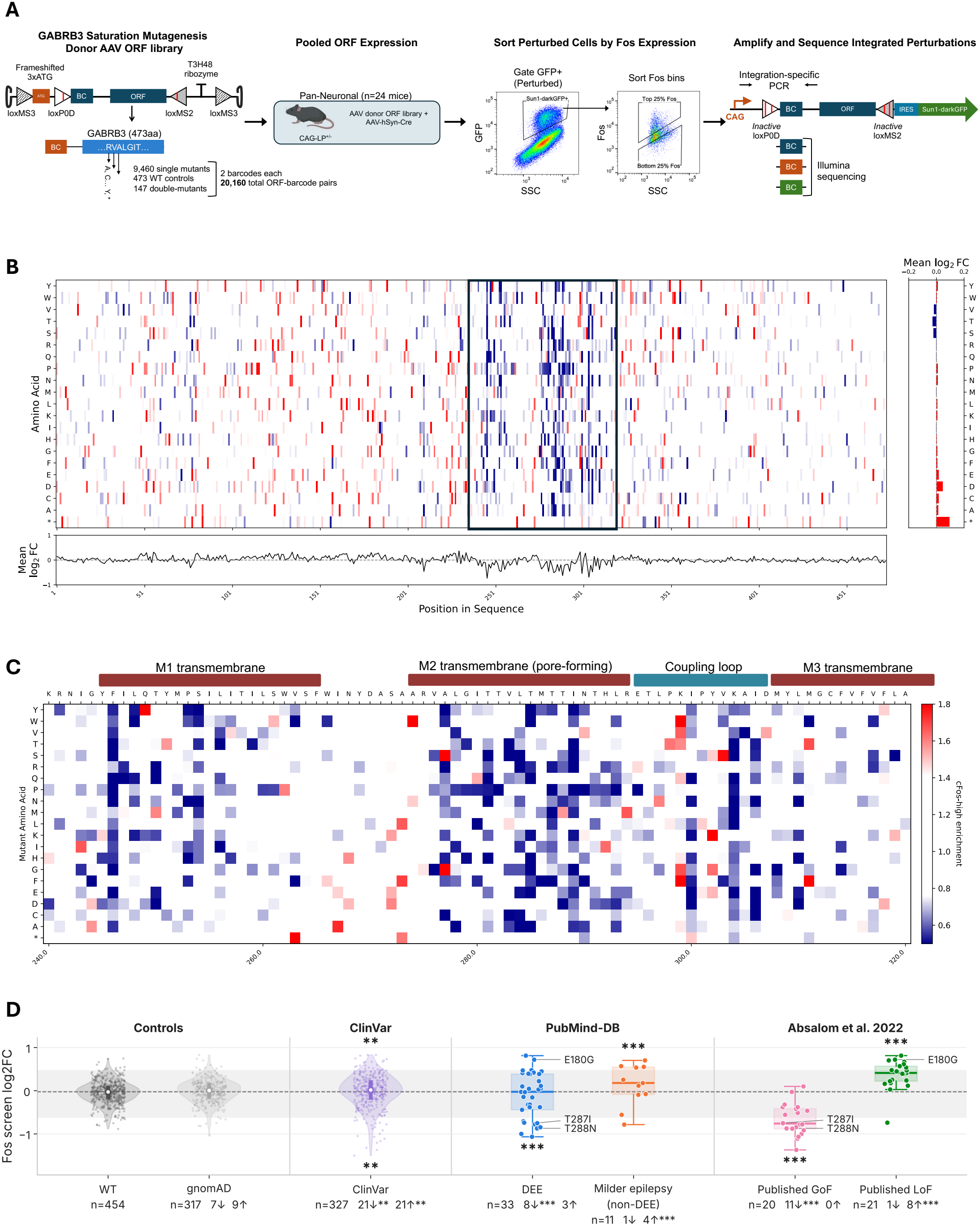
Saturation mutagenesis of GABRB3 maps GoF and LoF variants onto receptor structure. (a) Schematic of the saturation mutagenesis screen. In the saturation mutagenesis library, each residue of GABRB3 were mutated to every other residue or a stop codon (marked with an asterisk). 473 copies of the WT GABRB3 gene were included as controls. Each mutant was paired with two barcode replicates for a total of 20,160 ORF-barcode pairs. The saturation mutagenesis library was cloned into the LP-AAV-donor vector and injected (2.5e11vg/mouse) alongside AAV-hSyn-Cre (3e11vg/mouse) into 24 CAG-LP^+/-^ animals. After 6 weeks, nuclei were purified from mouse cortices and staining, sorting, library prep, and sequencing proceeded as before. (b-c) Heatmap of variant effects for all GABRB3 mutants. Variant effect was calculated as the log2FC in ORF abundance in Fos-high versus Fos-low bins, with barcode replicates and mouse replicates pooled. The color scale is shared with (c) with blue indicating GoF-like and red indicating LoF-like. The black box indicates the region presented in (c). Mutations to * indicate stop codons. (d) Fos screen log2FC for GABRB3 variants grouped by source. Section titles mark each source. Controls: wild-type (WT) copies (n=454) and gnomAD population variants (n=317). ClinVar: all variants found in the ClinVar database (n=327). PubMind-DB: literature-curated variants from patients with developmental and epileptic encephalopathy (DEE; n=33) or milder, non-DEE epilepsies (n=11). Absalom et al. 2022: variants classified by oocyte electrophysiology as gain-of-function (GoF; n=20) or loss-of-function (LoF; n=21). The grey band marks the 2.5-97.5 percentiles of the WT copies: log2FC −0.63 to +0.48. Asterisks mark groups with significantly more variants beyond the WT range than WT measurement noise would produce. The test is a one-sided exact beta-binomial against the WT copies, which assumes no particular distribution shape and accounts for uncertainty in the WT cut-off. P-values were Benjamini–Hochberg adjusted across all 12 tail tests: * q < 0.05, ** q < 0.01, *** q < 0.001.

To verify screen and library reliability, we confirmed the performance of the spike-in 71 ORF library (r=0.96 across two internal barcodes) and the concordance of shared GABRB3 variants present with distinct barcodes in both the spike-in and saturation mutagenesis library (Pearson r=0.87 with Deming slope=1.16 across n=7 variants) (**Figure S3**). Next, we examined the effect of all GABRB3 mutants on activity as reported by Fos levels (**Figure 5b**). We observed an increased density of functional mutants at aa50-80 and especially at aa240-310, consistent with the distribution of mutations observed in clinical reports^19^. The predominantly GoF variants at aa240-310 map onto transmembrane domains M1-M3, including the pore-forming M2, as well as the coupling loop (**Figure 5c**). This comprehensive structure-function analysis revealed several striking results. For example, mutation of F246, situated at the interface of the extracellular domain and transmembrane helix M1, to any other amino acid (but not a premature termination codon) results in a GoF phenotype. We also identified several positions, including the pore-lining A277, where mutations can give rise to both GoF and LoF phenotypes depending on the substituted amino acid. These results demonstrate the challenge of predicting variant function based on data such as phylogenetic conservation and highlight the value of large-scale variant characterization.

Finally, we examined how the GABRB3 saturation mutagenesis data maps onto genetic variants found in humans. We leveraged the WT GABRB3 genes in our library to define a null distribution of scores expected from measurement noise alone (n=454 WT copies after excluding low-abundance barcodes). We classified variants as putative GoF or LoF if they fell below the 2.5^th^ or above the 97.5^th^ percentile of this distribution. Population variants found in gnomAD (n=332), which are expected to be neutral, closely matched this null (2.2% below and 2.8% above WT range versus 2.5% expected) (**Figure 5d**). By contrast, DEE variants characterized as LoF or GoF through *in vitro* electrophysiology^19^ segregated by mechanism: 11/20 GoF variants scored below the WT range and 0/20 above it, whereas 8/23 LoF variants scored above the range and 1/23 below it (q=1×10^-10^ and q=7×10^-7^ respectively, exact beta-binomial test, Benjamini–Hochberg corrected). Next, we examined clinical variants annotated in the PubMind-DB^63^. PubMind-DB variants associated with DEE were enriched for GoF scores (8/35; OR=12, q=2×10⁻□) whereas variants associated with milder epilepsies were enriched for LoF scores (4/13; OR=15, q=5×10^-4^). Finally, ClinVar variants were enriched symmetrically in both tails, with 21 of 327 (6.4%) below and 21 (6.4%) above the WT range (OR=2.7, q=0.005). This suggests that variants catalogued in ClinVar include both GoF-like and LoF-like alleles. Across all missense variants in the library, both tails were significantly enriched compared to the WT null: 123 variants had a stronger GoF score than every WT null against 18.8 expected (6.6-fold enrichment; exact distribution-free p=0.002; p=1×10⁻□□ assuming a t-distributed WT tail) and 75 variants scored above every WT copy, against 18.8 expected (4.0-fold; p=0.02 and 2×10⁻¹¹, respectively). This suggests an excess of approximately 100 GoF and 60 LoF variants. Together, these results demonstrate that our assay distinguishes GoF and LoF variants at scale, recapitulates the established association between variant function and clinical severity, and provides a functional framework for evaluating GABRB3 variants.

## Discussion

### The CAG-LP platform

In this study, we present a novel platform for performing well-controlled *in vivo* ORF screens. Our approach leverages the strengths of AAV gene delivery – efficient transduction of many cell types and low innate immune activation – while addressing its two major shortcomings: difficulty controlling transduction MOI and the absence of stable genomic integration. Although we applied this system only to ORF screening in neurons, we believe that it provides a general solution to performing controlled *in vivo* screens in a variety of cell types and contexts, including highly proliferative cells where episomal AAV genomes are rapidly diluted. Our approach only requires that a cell type be amenable to efficient AAV transduction. Due to capsid engineering efforts, this now includes cells of the central nervous system, peripheral nervous system, retina, heart, lung, and other tissues^64^. Likewise, although we performed screens using Fos levels and Perturb-Seq readouts, we anticipate applications with a wide range of endpoints, including spatial screens.

A key parameter of a pooled screening platform is the efficiency with which mosaic perturbations can be introduced, which determines the number of variants that can be studied per animal. We optimized the silencing mechanisms on our donor AAVs to enable high-MOI infection without leaky donor expression to maximize integration efficiency. At our standard dose of 1e12vg of viral donor, we routinely achieve integration in 15-25% of neurons and sometimes more (for example see **Figure 3c** where 20% of all nuclei, or 35-40% of neuronal nuclei, are perturbed), corresponding to approximately 1 million recovered perturbed nuclei per mouse cortex. Notably, while comparable transduction efficiencies can be achieved *in vitro* with few cells receiving more than one viral genome, neurons vary widely in how readily they are transduced *in vivo*, so a substantial fraction of cells transduced with standard AAV vectors receive multiple genomes even when the overall transduction rate is lower.

Alongside its advantages, the CAG-LP screening approach has several limitations. First, integration efficiency is highly dependent on donor AAV titer, necessitating high-quality viral packaging. Second, we observed that landing pad integration efficiency is dependent on Cre expression levels, with some germline Cre driver lines mediating inefficient integration. As a result, we designed an AAV Cre-dependent Cre based on the Beatrix design^65^ and demonstrated that this construct can boost integration efficiency in desired cells with minimal leaky expression. Finally, we found that most landing pad integration occurs 3-4w following PHP.eB RO injection in adult animals. Integration kinetics constrains the timing of experimental perturbation and may be faster with other forms of payload delivery.

### Variant effects on neuronal activity

To examine DEE variant effects, we established a Fos-based sorting screen for regulators of neuronal activity. The validity of this screening approach is supported by 1) the performance of control constructs such as Fos and Kir2.1, 2) the reproducibility of variant-mediated effects across replicates and conditions, 3) the concordance of the

Fos sort-based results and transcriptional characterization of the same variants, and 4) the concordance of our variant calls with results from *in vitro* variant characterization. Given the importance of neuronal activity changes across various *in vivo* contexts and disease states, we envision broad applications for this pooled Fos-based screening approach.

Several conclusions emerge from our large-scale study of variant effects on neuronal excitability. First, we observed strong concordance between variant functions characterized *in vitro* and their impacts on neuronal activity in intact brains. This suggests that, at least for channelopathies, *in vitro* characterization has excellent readthrough of *in vivo* variant functional consequences. One exception was NaChBac, a bacterial voltage-gated sodium channel intended as a hyperexcitability control which caused neutral to mildly silencing effects in our screens. The expression levels achieved in the CAG-LP model may have been insufficient to drive NaChBac-mediated hyperexcitability, or, prolonged depolarization caused by NaChBac expression may have led to depolarization block or compensation. Further experiments are needed to distinguish and confirm these possibilities. Second, we found many variants observed in patients did not impact neuronal excitability in our assay. In part, this reflects the field-wide challenge of distinguishing causal from bystander mutations, even in disease risk genes. However, our approach may also be best suited to detect variants with stronger effects on neuronal activity, leaving the effects of milder variants, such as variants that act through haploinsufficiency, unmapped. Finally, our study of GABRB3 revealed an estimated 100 GoF and 60 LoF variants using conservative cutoffs. We hope that this set of functional variants will power *in silico* structural approaches and follow-up studies to understand the precise molecular mechanisms by which mutations in various domains of the GABRB3 converge onto DEE clinical consequences.

A key finding of our work is the strong potency of DEE-associated GoF variants. We found that many GoF variants mediated strong reductions in neuronal activity across the Fos sort-based and transcriptional readouts. Indeed, the dosage titration experiment revealed that six variants in the initial 59 ORF screen silenced neuronal activity at low expression levels more potently than Kir2.1, a double-mutant version of an inwardly rectifying potassium channel that was designed to maximize silencing^36^. By contrast, LoF variants caused more modest increases in excitability and required higher doses, likely explained at least in part by the need for higher protein levels to mediate dominant-negative effects. The strength of the GoF phenotypes demonstrates the challenge of cellular compensation in the context of GoF ion channel mutations; given the timing of payload integration (largely 3-4w post-injection) and screen harvest (6w post-injection), the activity changes that we detect in our screens likely persist over weeks despite cellular efforts at compensation. Notably, we detected a shared transcriptional response to silencing by GABA_A_ receptor and potassium channel variants without evidence of distinct pathway-specific compensation directed by each family of variant. This convergence points to transcriptional compensation that emerges downstream of variant effect on neuronal activity, suggesting limited specificity in neuronal responses to perturbations altering their activity.

## Methods

### Mice

All animal care and experimental procedures were performed in accordance with protocols approved by the Harvard Standing Committee on Animal Care and guidelines described in the NIH Guide and Use of Laboratory Animals. The following mouse strains were used: C57BL6/J (Jackson Labs #000664) and Rbp4-Cre (GENSAT #RP24-285K21). In all experiments male and female mice were used.

### Generation of the CAG-LP mouse

Starting at the 5’ end, the CAG Landing Pad contains the following elements: the Adenovirus splice acceptor and SV40 PolyA sequence (to terminate endogenous Rosa locus transcription), a CAG promoter, the loxP0D-LE mutant sequence (TACCGttcgtataGTATAAATtatacgaagttat), a 3x SV40 PolyA stop cassette, the loxMS2-LE mutant sequence (ataacttcgtataGCGCATCTtatacgaaCGGTA), the ECMV IRES sequence, the Sun1 coding sequence^31^ fused to the ShadowG variant of darkGFP^32^ and 6xMyc tag, a WPRE element, a bGH PolyA sequence, and an SV40 PolyA sequence. The insert sequence was synthesized (GenScript) and cloned into the Rosa26 locus homology arms from pR26 CAG AsiSI/MluI^66^. pR26 CAG AsiSI/MluI was a gift from Ralf Kuehn (Addgene plasmid # 74286; http://n2t.net/addgene:74286; RRID:Addgene_74286).

The CAG-LP knock-in mice were generated by CRISPR zygote microinjection and homology-directed repair^66^ by the Harvard Genetic Manipulation Facility. On-target insertion of the targeting cassette was confirmed by PCR using the following primers^66^:

R26F3: CTGCCCGAGCGGAAACGCCACTGAC
SAR: CCTGGACTACTGCGCCCTACAGA

Mice were genotyped (Transnetyx) using the Sun1-GFP probe set previously reported^8^. The primer and probe sequences are:

Sun1-GFP Fwd: CTACCGGTTCCGAGTCCAC
Sun1-GFP Rev: CCCCTCCGCCAGAGC
Sun1-GFP Reporter: CCACGCCTCCCTGGATG

### Design and cloning of the AAV-LP-donor vector and controls

The AAV-LP-donor vector contains a cloning site flanked by the loxP0D and loxMS2 sites to mediate landing pad integration. Outside of the lox sites, the vector contains a 5’ translational start cassette (three repeats of the consensus Kozak sequence GCCACCATG). This cassette is designed for mRNA generated from unintegrated AAVs to be translated out-of-frame compared to the encoded ORF. To avoid the possibility of translational re-initiation at the encoded ORF^67^, we ensured that the out-of-frame translation product extends beyond the start codon of the encoded ORFs. We also placed a T3H48 self-cleaving ribozyme sequence at the 3’ end of AAV ORF screen donor^33^ to destabilize transcripts generated from unintegrated AAVs. Both the translational start cassette and T3H48 ribozymes sequences lie outside the lox sites that mediate genomic integration and therefore are not integrated into the landing pad. Finally we included two matched lox sites (loxMS3: spacer sequence ATAATGTA) directly adjacent to the AAV ITRs. Cre-mediated recombination of these matched lox sites results in the circularization of the AAV payload.

The AAV-LP-donor insert sequence was synthesized (Twist Biosciences) and cloned into ITRs from the self-complementary AAV pscAAV-GFP^68^. The donor sequence was verified by whole plasmid sequencing (Plasmidsaurus). We detected a commonly reported ITR deletion of the B-B’ loop^69^ in some plasmid preps but did not observe an effect of this mutation on viral packaging efficiency. The H2B-mCherry and H2B-GFP coding sequences were codon-optimized, synthesized, and cloned into the AAV-LP-donor (Twist Biosciences).

### AAV Packaging and Injection

Plasmids were packaged into AAVs with the PHP.eB capsid using triple plasmid transfection and crude AAV lysate purification as previously described^70^. AAV titers were determined by qPCR. Viruses were delivered by retro-orbital injection into adult mice (6-10w) for all experiments. Viruses were diluted in PBS for an injected volume of 100µL.

### Nuclei extraction and staining

Dissected cortex tissue from each mouse was dounced in 5ml of cold HB buffer (0.25 M sucrose, 25 mM KCl, 5 mM MgCl2, 20 mM Tricine-KOH, pH 7.8, 1 mM DTT, 0.15 mM spermine and 0.5 mM spermidine) with 20 strokes of the loose pestle. 320ul of 5% IGEPAL-CA630 was added before 15 strokes with the tight pestle. Dounced tissue was passed through a 40µm cell strainer (Millipore Sigma BAH136800040). Nuclei were fixed with 1% PFA for 10 minutes at 4C before quenching with 312.5ul of 2M glycine. Fixed nuclei were spun down (2000g x 10 minutes) and then resuspended in 10ml of 22% iodixanol solution and layered on top of 1ml of 43% iodixanol solution. Nuclei were spun at 10,000g for 30 minutes and collected from the 22% to 43% interface. Nuclei were washed once with HB buffer and resuspended in blocking buffer (PBS with 1:100 FcX [Biolegend],1% UltraPure BSA, 0.05% dextran sulfate, 0.2% Tween). Nuclei were incubated in blocking buffer with primary antibodies for 1h on ice, washed 3x with wash buffer (PBS with 1% UltraPure BSA, 0.05% dextran sulfate, 0.2% Tween), incubated with secondary antibodies and DAPI for 1hr, and then washed 3x with wash buffer before analysis or sorting. Antibodies used were:

Anti-NeuN (Biolegend 834501, 1:800)
Anti-GFP (Biolegend 338002, 1:500) Anti-Fos (Cell Signaling 2250S, 1:500)
Anti-Mouse Alexa Fluor 647 secondary antibody (Thermo Fisher A-21235, 1:1000)
Anti-Rat Alexa Fluor 488 secondary antibody (Thermo Fisher A11006, 1:1000)
Anti-Rabbit Alexa Fluor 647 secondary antibody (Jackson Immunoresearch 111-605-003, 1:1000).

### Design and cloning of ORF library

We performed a literature search for potassium channel and GABA receptor variants that give rise to epilepsy, with a particular focus on gain-of-function variants. The set of 71 ORFs included in the screen is provided in Supplemental Table 1. Due to our initial use of scAAV vectors that have reduced packaging capacity, we focused on proteins with a coding sequence of 2000bp or less. For each variant, we included the WT version of the protein for comparison. As controls, we included the coding sequence of mouse Fos as well as Kir2.1 (the E224G/Y242F double-mutant designed for maximum silencing), mutKir2.1, NaChBac, and mutNaChBac as previously described^36^. The set of ORF coding regions was synthesized (Twist Biosciences). To add barcodes to the ORFs, we used PCR amplification with primers that contained a 20bp 5’ barcode and an upstream BbsI cloning site. PCR-amplified ORFs were cloned into the AAV-LP-ORF screen donor (with loxRE half-mutant arms) by Golden Gate assembly.

### Design and cloning of uORFs

The uORF alleles have the following sequences:

uORF control (no uORFs for full expression): CGACCACTACCCTTGCCATTGCCTCTTACACACCCCGATACAGTCATTCTGCAAGGTTTGCGGGGCATCGCT

uORF1: TTT<u>ATG</u>GCCTCGAGACAATACGGCTCGCAATACACAGTTTACCGCATCTTGCCCCAACTGACAAACTGTGCT

uORF2: TTT<u>ATG</u>GCCTTT<u>ATG</u>GAACGCGCGCATCTGGAAAAGAGGCCAAGTTCGATCCGTACTCCGACGTACGATCAA

uORF3: TTT<u>ATG</u>GCCTTT<u>ATG</u>GAATTT<u>ATG</u>GCATCCATTTCCCTCATTCACCAGCTTGCGAAGTCCACATTGGTATAT

uORF6: TTT<u>ATG</u>GCCTTT<u>ATG</u>GAATTT<u>ATG</u>GCATTT<u>ATG</u>GGCTTT<u>ATG</u>GGATTT<u>ATG</u>GGTCACAGCTGGTGGGGATTC

uORF Silent (3x consensus Kozak): gccacc<u>atg</u>gggGCACTACCGACAGGTACGgccacc<u>atg</u>gatGGTCTGTGGCCGGGTCAAgccacc<u>atg</u>gaA

These sequences were synthesized upstream of GFP for the lentivirus test or amplified and cloned by Golden Gate cloning upstream of H2B-mCherry or the ORF library in the AAV-LP-donor constructs.

### Design and cloning of GABRB3 saturation mutagenesis library

We designed a two-step cloning strategy to generate the saturation mutagenesis library with each variant paired with a pre-defined 20nt 5’ barcode. We broke the GABRB3 protein coding sequence into 12 fragments of approximately 120bp each, with mutants in each fragment being cloned as one pool. We synthesized oligonucleotide libraries for each fragment, encoding the barcode, a BsmBI cloning cassette, and the mutant sequence. These pools were cloned by Golden Gate assembly into C-terminal recipient vectors encoding the C-terminus of GABRB3 downstream of each mutagenized pool. Then we used the BsmBI cloning cassette to reconstitute the remaining N-terminus of the GABRB3 protein coding sequence while retaining the linkage of the 5’ barcode to the appropriate variant. The 473 control sequences were matched to each position, so they were cloned across all 12 pools. We used whole-plasmid sequencing to verify sequences after two steps of cloning, obtaining >80% mutation-free constructs with correct barcode-variant pairings.

### ORF screening protocol

For pan-neuronal screens (71 ORF library pan-neuronal, uORF dosage screen, and GABRB3 saturation mutagenesis screen), CAG-LP^+/-^ mice (6-8w old) were injected RO with 3e11vg AAV-hSyn-Cre and 1e12vg of the appropriate library (except the GABRB3 saturation mutagenesis library was injected at only 2.5e11vg/mouse due to limited viral titers). For Rbp4-Cre screens, Rbp4-Cre^+/-^; CAG-LP^+/-^ mice (6-8w old) were injected with 1e12vg of the 71 ORF library and 3e11vg of AAV-hSyn-Cre-dependent-Cre, a construct designed based on the Beatrix Cre-dependent-Cre plasmid^65^. Mice were sacrificed and nuclei were purified 6 weeks after injection.

Nuclei were purified, fixed, and prepared for staining as described above. Nuclei were stained with anti-Fos (Cell Signaling 2250S, 1:500) and anti-GFP (Biolegend 338002, 1:500) for 1h at 4C, washed 3x with wash buffer, and then stained with secondary anti-rabbit 647 (Jackson Immunoresearch 111-605-003, 1:1000) and anti-rat 488 (Thermo Fisher A11006, 1:1000) antibodies and DAPI for 1h at 4C. Nuclei were washed 3x with wash buffer and resuspended in 1ml of wash buffer for sorting.

Nuclei were sorted on the BD Biosciences FACSAria sorter. Singlet nuclei were identified based on DAPI signal and Sun1-darkGFP+ nuclei were gated based on Alexa 488 signal. Singlet neuronal nuclei were sorted based on Fos expression compared to side scatter (SSC), with the top 25% and bottom 25% collected into separate tubes.

PFA-induced crosslinks were reversed and genomic DNA was extracted from purified nuclei using ethanol precipitation. Sorted nuclei were resuspended in 100ul of extraction buffer (1% SDS, 10mM EDTA, 50mM Tris-HCl pH 8) and incubated at 65C for 15 minutes. Then 2ul of RNase A (Qiagen) was added and samples were incubated at 37C for 30 minutes. Proteinase K (10ul of Qiagen 20mg/ml) was added and samples were incubated at 37C for 2h then 95C for 30 minutes. For precipitation, 1/9th final volume (15ul) of 5M NaCl and 300ul 100% EtOH were added to each sample and samples were incubated overnight at −20C. Samples were centrifuged at 13,000rpm for 30 minutes, pellets were washed 2x with 80% ethanol and air-dried for 5 minutes before resuspending with 50 ddH2O. The barcodes from integrated ORFs were amplified by PCR, using HotStart Q5 (NEB) and the following primer sequences:

PCR F overhang: gtgactggagttcagacgtgtgctcttccgatcgatttgataccgcgggccct

PCR R overhang: acactctttccctacacgacgctcttccgatctagctcgatggaggataccca

A second round of PCR was used to add the P5 and P7 adaptors as well as unique indexing primers to each sample. The following primers were used (where NNNNNNN indicates a sample-specific index):

PCR2 F: CAAGCAGAAGACGGCATACGAGAT[NNNNNNN]gtgactggagttcagacgtgt

PCR2 R: AATGATACGGCGACCACCGAGATCTacactctttccctacacgacgctcttccgatct

The samples were pooled, purified by gel extraction, and submitted for Illumina Sequencing.

### Analysis of sequencing reads

We filtered out reads that did not contain the expected initial sequence (common region of the donor AAV) and end (genomic sequence from the CAG-LP mouse). Next, we counted the instances of each ORF barcode (perfect 20bp matches only) in each sequenced sample. To account for differences in read depth across samples, we normalized the abundance of each ORF barcode to the total number of aligned barcodes in that sample. To calculate enrichments in the Fos-high versus Fos-low fractions for each mouse, we divided the normalized abundance of each ORF (internal barcode replicates summed) in the Fos-high sample by the normalized abundance in the Fos-low sample for each mouse. To calculate an overall screen fold-change, we summed the normalized abundance of each ORF across the Fos-high and Fos-low replicates and calculated the ratio between the summed values. For calculating screen significance, we used the MAGeCK (v0.5.9.5) robust rank aggregation test^71^.

### ORF Perturb-Seq Screen

6 week old Rbp4-Cre^+/-^; CAG-LP^+/-^ mice (n=2) were injected RO with 1e12vg of barcoded 71 ORF library in the AAV-LP-donor vector (with full expression using uORF control) and 3e11 AAV-Cre-dependent-Cre. After 6 weeks, mice were injected with 45mg/kg of pentylenetetrazole (PTZ) and observed to confirm induced seizure behavior. Mice were sacrificed 90 minutes after injection and nuclei were purified and stained as described before, except with the addition of RNAse inhibitor (0.1U/ul Sigma Protector RNAse inhibitor cat no. 3335402001) in the homogenization and staining buffers. Sun1-GFP+ nuclei were sorted and processed according to the manufacturer’s 10X Flex V1 protocol, starting with overnight PFA fixation. To detect ORF barcodes, we designed custom LHS probes binding to the vector backbone adjacent to the barcodes and RHS probes spanning each 20bp barcode and the 5bp adjacent. These probes were designed with the 10X Flex CRISPR library TruSeq2 adaptors to enable dial-out and selective amplification for deeper sequencing and were used at 800nM alongside whole-transcriptome probe hybridization. Libraries were sequenced on the NovaSeq X.

### Perturb-Seq data analysis

Reads were processed and aligned using the Cell Ranger Multi v9.0.1 pipeline. Nuclei were filtered for unique gene counts between 2000 and 8000. Cell types were called using MapMyCells^72^ and only nuclei with a bootstrap probability >0.7 at the subclass level were kept. We assigned nuclei to an ORF perturbation if the dominant barcode detected accounted for 60% or more of the total barcode UMIs in that nucleus. We confirmed that cells with exactly 1 barcode UMI reproduced the variant-dependent transcriptional phenotypes of nuclei called with more stringent UMI thresholds and therefore did not set a minimum UMI threshold.

## Acknowledgements

We thank Olúmidé Fagboyegun, Matt Johnson, Isabella Hurvitz and other members of the Stevens and Sabatini labs for helpful conversations, advice, and technical assistance. We thank Viraga Haridas of the Boston Children’s Hospital Flow and Imaging Cytometry Resource for assistance with cell sorting. This work was supported by the William F. Milton Fund (T.K.), the Harvard Society of Fellows (T.K.), the William Randolph Hearst Fund (T.K.), the Nancy Lurie Marks Foundation (T.K.), a Harvard Brain Institute Bipolar Seed Grant (B.L.S.), a R&D Impact Foundation Neurobiology Spark Grant Fund Award (B.L.S.), Conte Center for Neuroimmune Studies (Grant number: GENFD0002315408), NINDS (R35NS137336 B.L.S), Stanley Center for Psychiatric Research Gift at Broad Institute (B.S.), and Howard Hughes Medical Institute (B.S. and B.L.S.).

---

**Figure S1.**
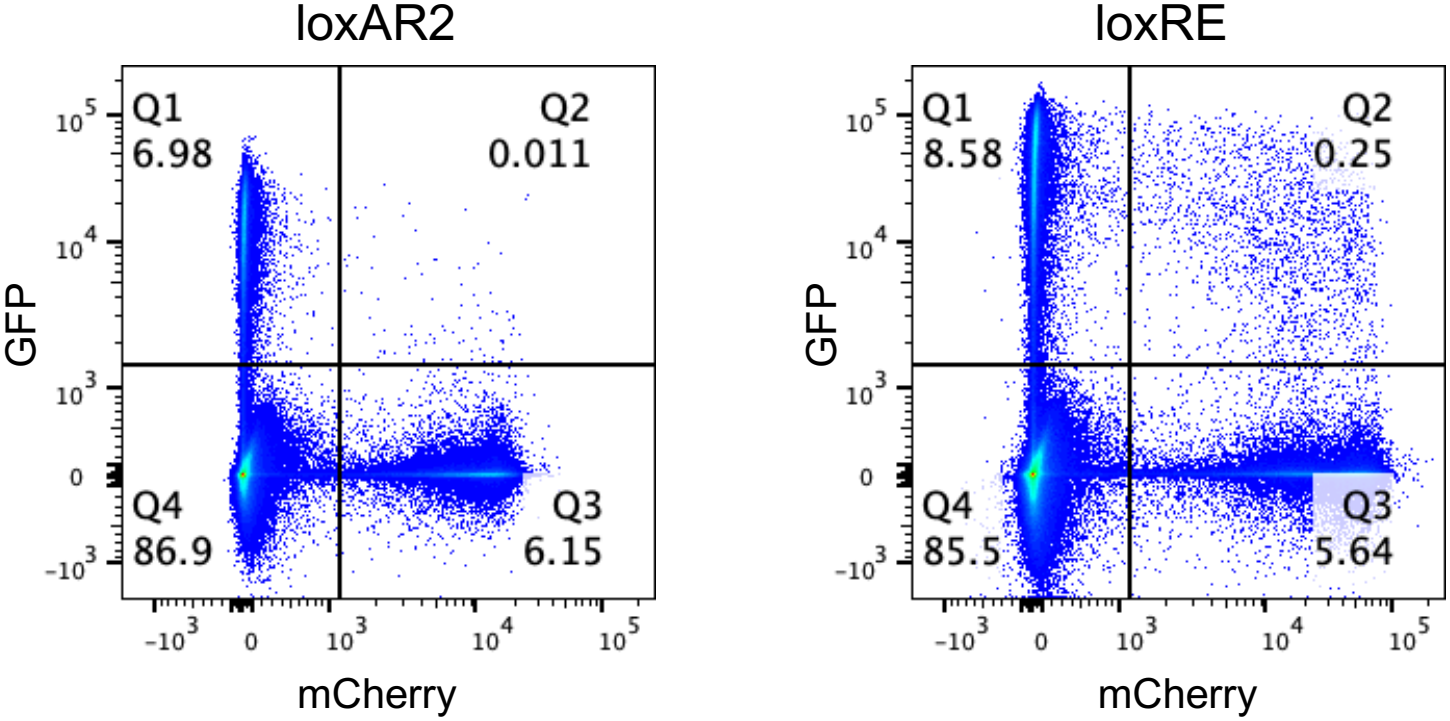
Mosaic landing pad integration is mediated by donors with loxAR2 and lox71 half-mutant arms. Flow cytometry showing mCherry and GFP signal in nuclei from CAG-LP^+/-^ mice injected with AAV-LP-donor-H2B-mCherry (5e11vg) and AAV-LP-donor-H2B-GFP (5e11vg) and AAV-hSyn-Cre (3e11vg). The left panel shows mosaic integration when the AAV-LP-donor constructs used loxAR2 half-mutant lox sites and the right panel shows AAV-LP-donor constructs with lox71 half-mutant lox sites. Using lox71 resulted in modestly more double-positive cells (0.25% versus 0.01%) but also higher expression, likely due to the ATG sequence in the loxAR2 mutant arm. As a result, we used lox71 in our ORF screens.

**Figure S2.**
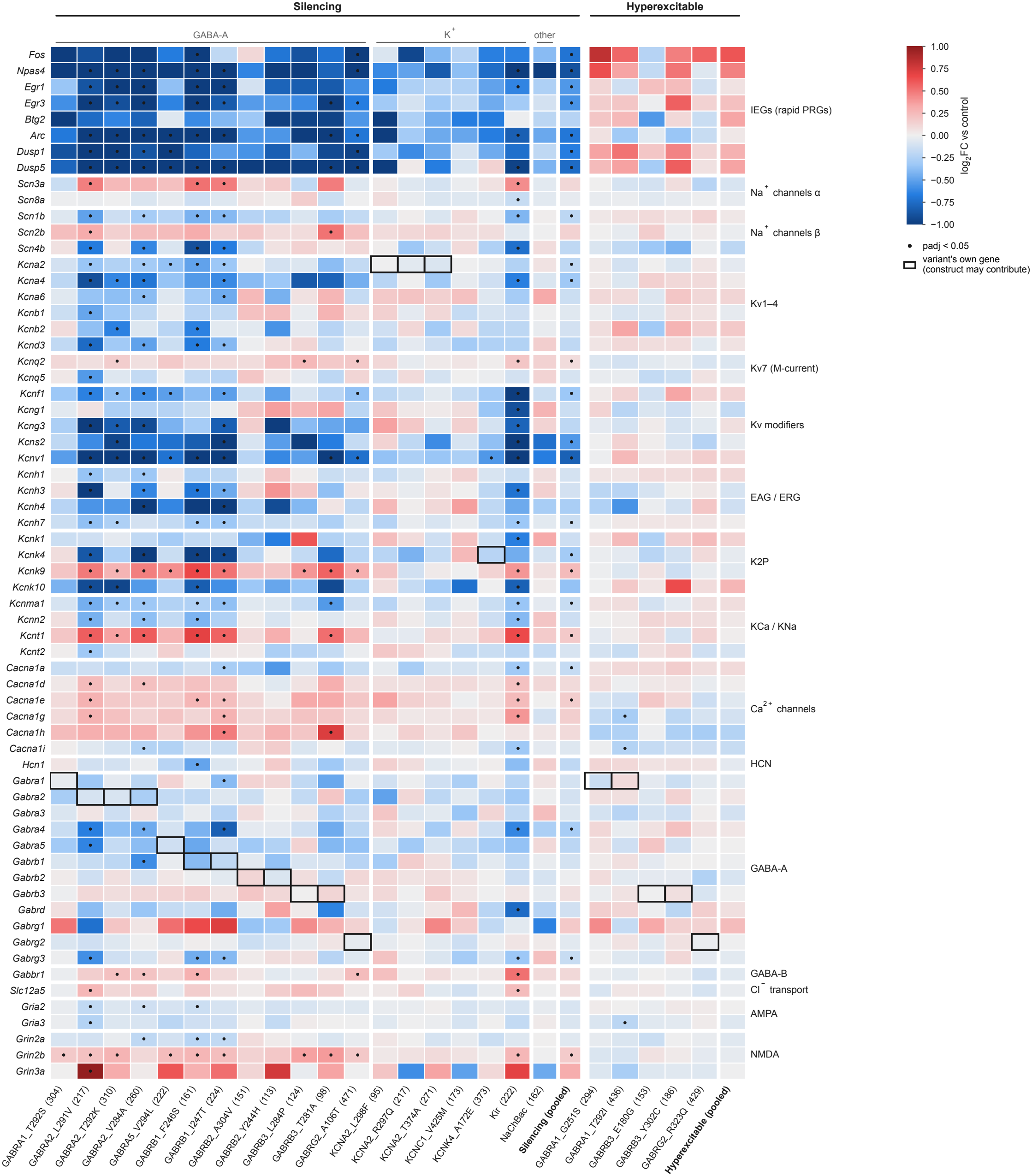
Heatmap of transcriptional changes in cells expressing variants versus control constructs in L5 neurons. Columns are individual variants, grouped as silencing or hyperexcitable, followed by each set pooled. Numbers in parentheses are cells per variant. Per-variant fold changes come from a pseudobulk PyDESeq2 model with each variant as a separate group. Dots mark adjusted P < 0.05 (Benjamini–Hochberg).

**Figure S3.**
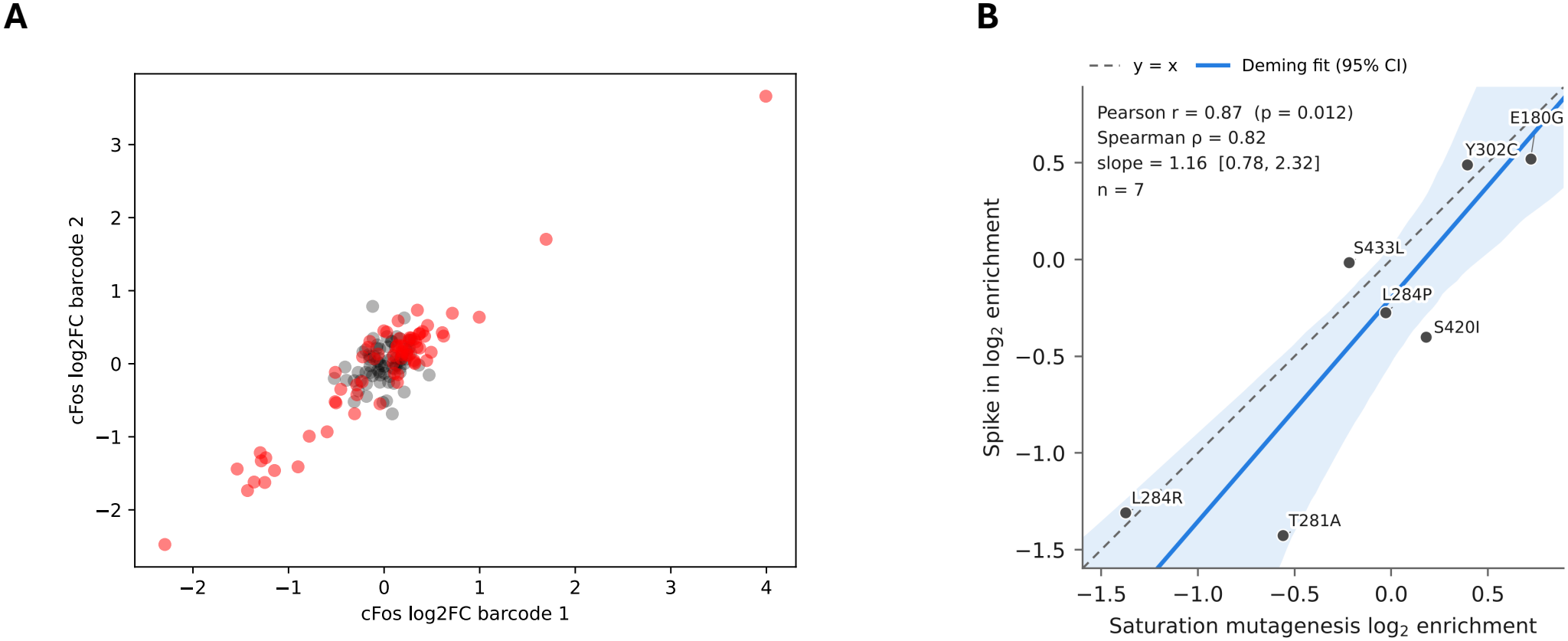
Spiked-in controls confirm reproducibility of GABRB3 saturation mutagenesis screen. (a) The log2FC of the two barcode replicates of each ORF in the spiked-in 71 ORF library with uORF control (full expression, red dots) and uORF silent (unexpressed controls, black dots). (b) Comparison of the log2FC of the seven GABRB3 variants present with distinct barcodes in both the spike-in (y-axis) and the pooled saturation mutagenesis library (x-axis).

